# TfR-shuttling of Aβ antibodies enhances recruitment of microglia to parenchymal amyloid plaques

**DOI:** 10.64898/2026.12.07.771569

**Authors:** Albert K. Serweta, Morgan M. Clarke, Eugene A. Katrukha, Ann-Katrin Wolf, Nils O’Brien, Severine Bandinelli, Niels Janssen, Urs Langen, Jens Niewoehner, Ihor Smal, Roberto Villaseñor, Lukas C. Kapitein

**Affiliations:** Cell Biology, Neurobiology and Biophysics, Department of Biology, Faculty of Science, Utrecht University, Utrecht, The Netherlands; Roche Pharma Research and Early Development, Roche Innovation Center Basel, Switzerland; Roche Pharma Research and Early Development, Roche Innovation Center Munich, Germany

## Abstract

Transferrin Receptor (TfR)-shuttling promotes transport of amyloid-targeting monoclonal antibodies (mAb) across the blood-brain barrier, yet how shuttling changes engagement with amyloid plaques and microglia is unknown. Here we combined light-sheet and super-resolution microscopy to determine the fate of a shuttled mAb (BrS-mAb) in huTfRxAPP^SL^ mice, from whole-brain down to the nanoscale. BrS-mAb was redirected from vascular structures to parenchymal amyloid plaques, leading to a twenty-fold improvement in target engagement compared to a non-shuttled mAb. At the nanoscale, BrS-mAb engaged both the compact core and the diffuse corona of amyloid plaques, with antibody-decorated Aβ also found inside CD68-positive microglial phagolysosomes. Thus, TfR-shuttling changes the biodistribution of amyloid-targeting mAbs without altering their nanoscale binding to amyloid plaques, thereby enhancing overall engagement and microglial recruitment.

---

Amyloid-β (Aβ) immunotherapy is the first disease-modifying therapy for Alzheimer’s disease (AD) in which anti-Aβ monoclonal antibodies (mAbs) trigger plaque clearance by activating microglia [1, 2]. Clinical benefit, however, requires high and sustained dosing, because conventional antibodies cross the blood-brain barrier (BBB) inefficiently and post-mortem studies of treated patients indicate that amyloid plaque engagement remains incomplete [3, 4]. In addition, the main dose-limiting adverse effect of this drug class is amyloid-related imaging abnormalities (ARIA) [1, 2, 4, 5]. Shuttling of biologics via transferrin receptor (TfR)-mediated transcytosis increases their brain exposure after peripheral administration and has been clinically validated for enzyme delivery [6]. Consistently, in the ongoing Phase 1b/2a Brainshuttle™ AD trial, trontinemab, an anti-Aβ antibody carrying a monovalent TfR-binding Brainshuttle™ module (BrS) [7, 8] produced rapid amyloid lowering at doses substantially below those of conventional anti-Aβ mAbs [9]. Surprisingly, the reported ARIA incidence was low despite the rapid plaque clearance [9]. Previous work revealed that shuttling not only increases the total amount of antibody reaching the brain, but also changes its route of entry [10]. Yet, it is unknown how this new mode of transport affects engagement with plaques and microglial activation.

To directly compare the biodistribution, plaque engagement and microglial response of a shuttled (BrS-mAb) and a non-shuttled (mAb) Aβ antibody, we used a multiscale microscopy approach, spanning from whole-brain light-sheet imaging to nanoscale expansion microscopy, in huTfRxAPP^SL^ mice. These mice express humanized TfR and develop age-dependent Aβ plaques through overexpression of human APP carrying the Swedish (K670N/M671L) and London (V717I) mutations [11]. We first compared global brain distribution by administering fluorescently labelled mAb (AF750) and BrS-mAb (AF647) to the same animals, followed by brain clearing and light-sheet microscopy. The BrS-mAb dose was selected to be in the range of what previously demonstrated a pharmacological effect in mouse amyloidosis models [12]. The corresponding mAb dose was chosen to yield comparable brain exposure, adjusted to account for pharmacokinetic differences, injection volume and test item concentrations [13]. mAb was dosed two days before BrS-mAb and at a 5.7-fold higher dose (16 versus 2.8 mg/kg; Figure 1A). Both antibodies localized to discrete structures in the parenchyma, but mAb was more prominent in perivascular and circumventricular regions (Figure 1B-C, Supplementary Figure 1D, Movie S1).

**Figure 1.**
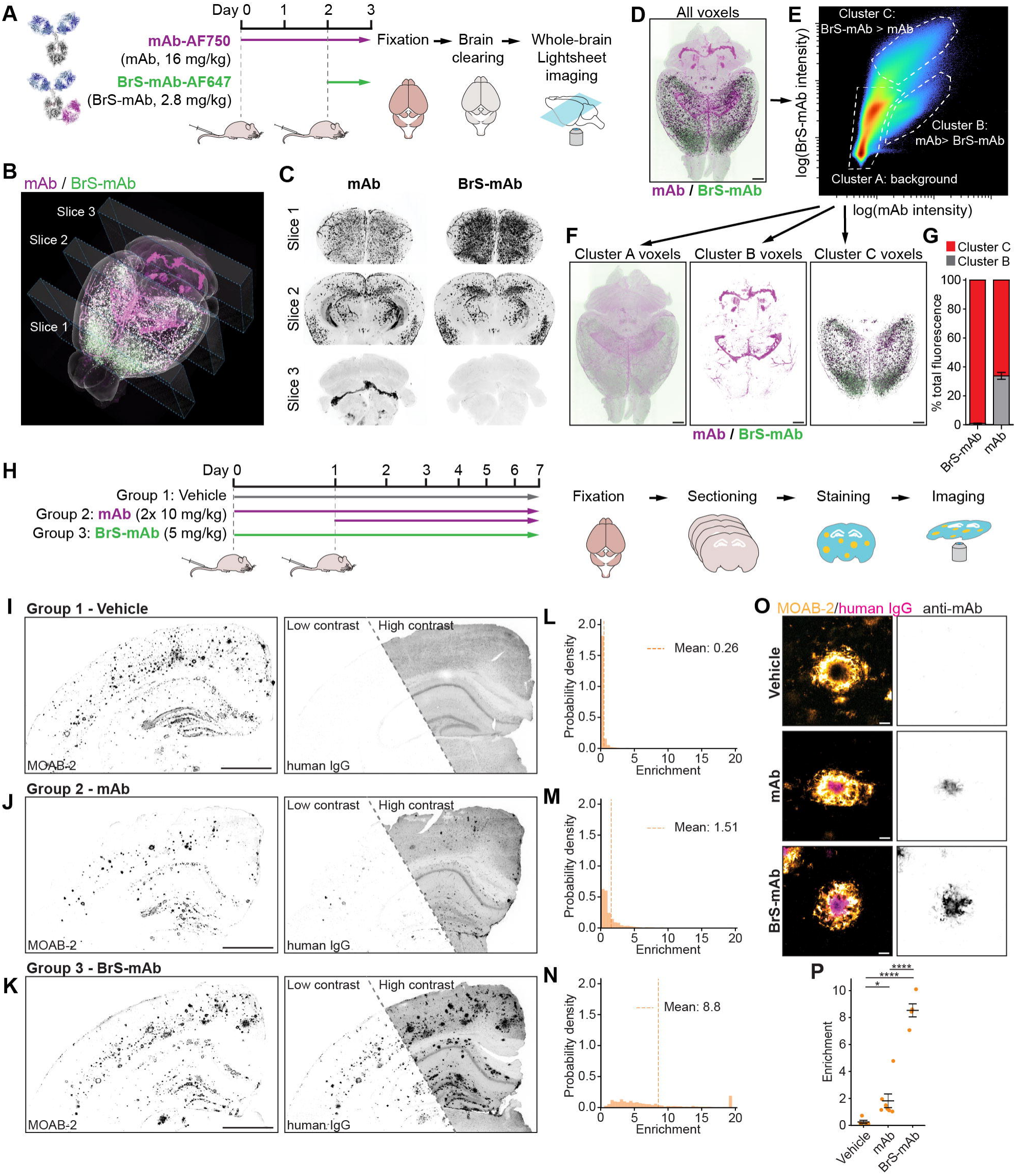
TfR-shuttling shifts anti-amyloid antibody targeting from vasculature to parenchymal amyloid-β plaques. (**A**) Schematic of experimental workflow of mAb-AF750 and BrS-mAb-AF647 administration in humanized TfRxAPPSL mice. (**B**) 3D render of mAb-AF750 and BrS-mAb-AF647 distribution in cleared mouse brain. (**C**) Maximum projections of coronal slices highlighted in (B). (**D, E**) 2D histogram (E) of voxel intensity distributions for mAb-AF750 and BrS-mAb-AF647, based on volume stack in (B and D). (**F**) Volumetric images assembled from the different voxel groups indicated in (E). (**G**) Percentage of BrS-mAb (left) or mAb (right) voxel fluorescence intensities found in either Cluster B or Cluster C (N=3 animals). (**H**) Schematic of experimental workflow of mAb and BrS-mAb administration in humanized TfRxAPPSL mice. (**I-K**). Representative images of mouse brain sections stained for amyloid plaques (MOAB-2) and human IgG. (**L-N**) Distribution of human IgG intensity per plaque, pooled from all animals per condition. (**O**) Representative images of individual amyloid plaques stained for MOAB-2 and human IgG. (**P**) Average of human IgG enrichment at plaques per animal (N=5-7 animals per group). Statistical testing: Linear mixed-effects model vehicle vs mAb p = 0.016; vehicle vs BrS-mAb p < 10^-4^; mAb vs BrS-mAb p < 10^-4^; Holm-adjusted; 5/7/5 animals, 3,055 ROIs). * p < 0.05, **** p < 0.0001. Scalebars: Panels D, F, I-K: 1 mm; Panel O: 10 μm.

To quantify this, we reduced the volumetric data to a 2D histogram in which voxels were binned based on their intensities in each fluorophore channel. This revealed three voxel clusters: (A) low in both channels, (B) high in mAb and low in BrS-mAb, and (C) high in BrS-mAb and low in mAb. Mapping these three clusters back onto the original volume showed that cluster A corresponded to background, cluster B to vasculature and ventricles, and cluster C to punctate structures in the brain parenchyma (Figure 1F, Movie S2). For each antibody, we calculated the percentage of its signal found in clusters B and C. This revealed that 99.1±0.3% of BrS-mAb localized to punctate structures in the brain parenchyma, whereas only 0.9±0.3% was found in vasculature and ventricles. In contrast, 66±3% of mAb signal localized to the brain parenchyma, with the remainder in vasculature and ventricles (see Figure 1G, Supplementary Figure 1). Thus, TfR-based shuttling strongly shifts the biodistribution of anti-Aβ away from perivascular and circumventricular regions toward the parenchyma.

Next, we assessed how TfR-based shuttling affects plaque targeting. We administered vehicle, mAb or BrS-mAb intravenously in separate cohorts of huTfRxAPP^SL^ mice. The BrS-mAb dose was selected to be in the range of what previously demonstrated a pharmacological effect in mouse amyloidosis models [12]. In order to compensate for the lower brain concentrations of the mAb despite its superior plasma half-life [13], the corresponding mAb dose was chosen approximately fourfold higher to obtain similar amyloid engagement with both molecules. mAb was dosed on two consecutive days (10 mg/kg each, 20 mg/kg in total) and BrS-mAb once (5 mg/kg)(Figure 1H). One week after the first dose, animals were perfused, fixed with PFA and brain sections were stained for human IgG to detect the injected antibodies and for Aβ (MOAB-2) to detect plaque regions. Compared with vehicle controls, both mAb and BrS-mAb cohorts displayed increased human IgG signals at plaques (Figure 1I–K,O).

We quantified this by measuring human IgG enrichment *E_IgG_* within Aβ plaques from the IgG intensity *I_IgG_* relative to the local background *B*, i.e. *E_IgG_* = (*I_IgG_* − *B*)/*B* (Supplementary Figure 2). The plaque-level enrichment distributions shifted stepwise across the three groups (Figure 1L–N). The mean enrichment per animal was 0.27 in vehicle controls, a 27% increase of IgG signal at plaques compared to background levels that likely reflects non-specific secondary-antibody binding or autofluorescence. The enrichment of IgG at plaques increased to 1.85 for mAb and 8.65 for BrS-mAb (n = 5/7/5 animals; Figure 1P). A linear mixed-effects model with animal as random effect showed significant differences between all three cohorts (vehicle vs mAb p = 0.016; vehicle vs BrS-mAb p < 10^-4^; mAb vs BrS-mAb p < 10^-4^; Holm-adjusted; 5/7/5 animals, 3,055 ROIs). Thus, at a 4-fold lower dose, TfR-mediated shuttling of BrS-mAb produced a 4.7-fold higher enrichment compared to mAb (p < 10^-4^), an almost twenty-fold improvement in target engagement.

The shuttling module could in principle change how an antibody engages with individual plaques, for example by altering access to the compact core relative to the diffuse corona. To test this, we compared the radial distribution of human IgG signal within individual plaques. We generated radial intensity maps of human IgG fluorescence within plaque regions (Figure 2A–C). A uniform distribution reaches 50% of its total fluorescence at a relative radius r_50_ of 0.71. For both mAb and BrS-mAb, r_50_ was lower than this (mean values 0.57 and 0.55; 1,161 plaques from 7 animals and 925 plaques from 5 animals, respectively), indicating enrichment toward the plaque center with no significant differences between the two groups (Figure 2C–D, Supplementary Figure 3A). Thus, BrS-mAb and mAb showed a similar radial distribution within plaques.

**Figure 2.**
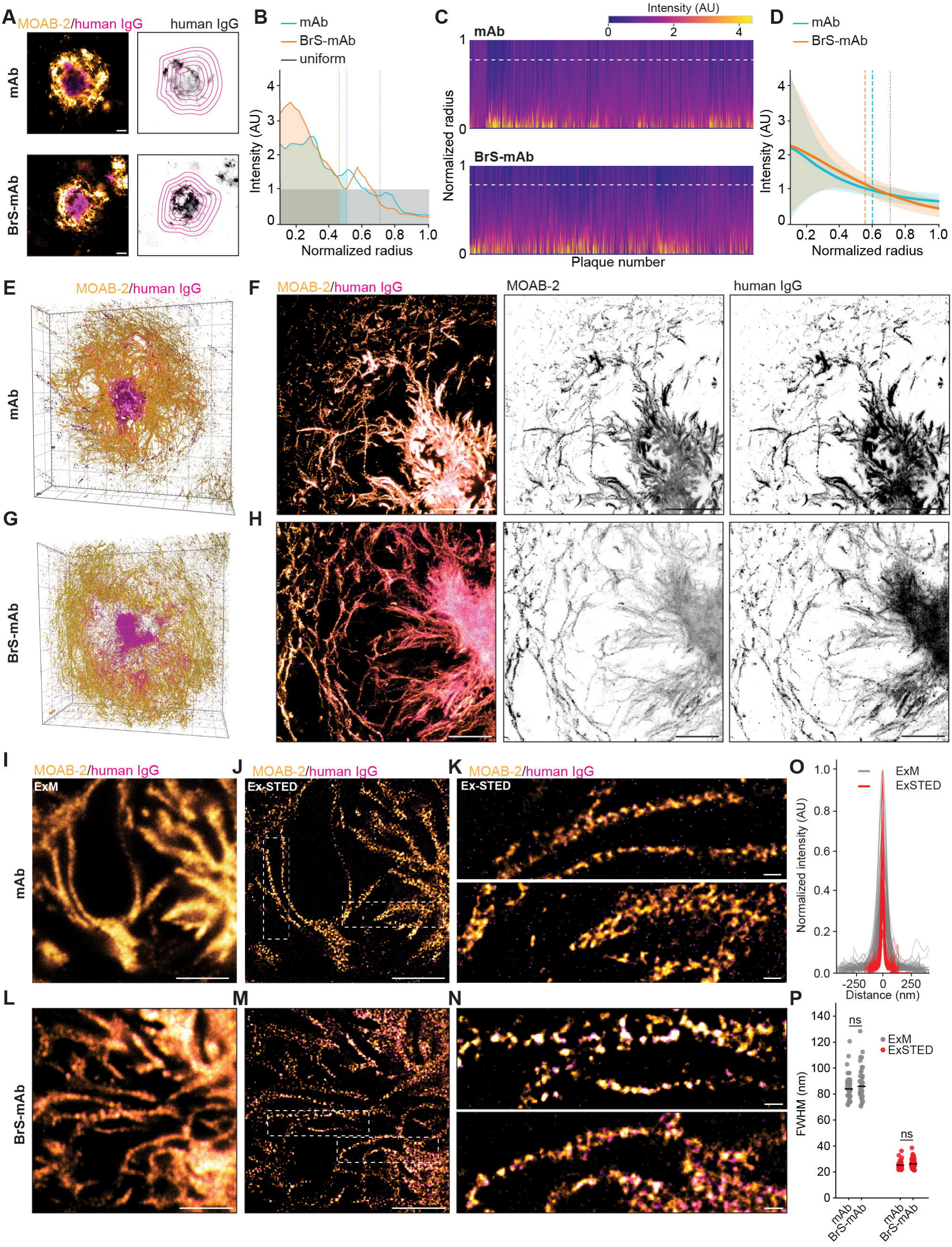
TfR-shuttle module does not alter nanoscale amyloid-β plaque engagement. (**A**) Representative images of plaques stained with MOAB-2 and anti-mAb in animals injected with mAb or BrS-mAb (left), and the regions used for radial binning (right). (**B**) Integrated radial intensity plot of anti-mAb signal from images shown in (A) and a uniform radial intensity distribution (horizontal line). Dotted, vertical lines represent radii at which 50% of total fluorescence are reached. (**C**) Montage of all individual radial intensity profiles of mAb and BrS-mAb. Each vertical pixel line represents one plaque profile (925-1161 plaques from 5-7 mice for BrS-mAb and mAb, respectively). (**D**) Average of all mAb and BrS-mAb radial intensity profiles shown in (C). Dotted, vertical lines represent radii at which 50% of total fluorescence are reached. (**E-H**) Volumetric render (E, G) and single planes (F, H) of amyloid plaques in 4-fold expanded mouse tissue, stained for MOAB-2 and human IgG, for animals injected with mAb (E, F) or BrS-mAb (G, H). (**I-N**) ExM and ExSTED images of amyloid plaques from mAb (I-K) and BrS-mAb (L-N) treated mice. K and N show zooms of J and M, respectively. (**O, P**) Line scans of fibril imaging using ExM and ExSTED (O) and distribution of fibril widths (FWHM) for mAb and BrS-mAb-treated mice. FWHM (ExM) = 87.5 nm, (ExSTED) = 26.2 nm. Scale bars: Panel A: 5 μm; Panels F-H: 5 μm Panels I-J, L-M: 1 μm; Panels K,N: 100 nm. Scalebars in Panels F-N are expansion-adjusted.

To analyze target engagement at the nanoscale, we turned to super-resolution microscopy. First, we imaged whole plaque volumes using Expansion Microscopy (ExM), which revealed that both mAb and BrS-mAb were present in the dense core and the fibrillar corona, with visible core enrichment consistent with the radial analysis (Figure 2E–H, Movie S3-4). To resolve antibody distribution at the level of individual fibrils, we combined ExM with stimulated emission depletion (STED) microscopy (ExSTED)[14]. In both mAb- and BrS-mAb-treated mice, human IgG puncta aligned with thin, MOAB-2-positive fibrillar structures (Figure 2I–N). The full-width at half-maximum (FWHM) of these structures was 87.5±1.3 nm by ExM and 26.2±0.4 nm by ExSTED, in original tissue dimensions (Figure 2O–P, n = 138 structures from 2 animals). Given the size of the antibody complexes, linkage effects and the resolution of STED imaging, these measurements are consistent with the 6-11 nm diameter of amyloid fibrils observed earlier in cryo-electron tomography [15] and super-resolution microscopy [16, 17]. Taken together, these results show that the shuttling module does not detectably alter the spatial engagement of antibodies within plaques.

Next, we investigated how TfR-shuttling affects microglial recruitment to individual Aβ plaques. Sections from the three cohorts were stained for human IgG, Aβ and microglia markers (IBA-1, see Figure 3 B-D). The number of plaque-associated microglia appeared higher in BrS-mAb-treated mice than in vehicle- or mAb-treated mice (Figure 3E–G). To quantify this, we calculated for each plaque the IBA-1 signal enrichment *E* of the IBA-1 intensity *I*_IBA-1_ relative to the local background *B*, i.e. *E*_IBA-1_ = (*I*_IBA-1_ − *B*)/*B* (Figure 3H). Mean IBA-1 enrichment was 0.92 in vehicle controls, a 92% increase over background levels that likely reflects the endogenous microglial response to Aβ aggregation. The enrichment increased to 1.32 and 1.71 after mAb and BrS-mAb treatment, respectively (Figure 3J). A linear mixed-effects model with animal as random effect showed significant differences between all three cohorts (vehicle vs mAb p = 0.017; vehicle vs BrS-mAb p = 2×10^-4^; mAb vs BrS-mAb p = 0.017; Holm-adjusted; 5/7/5 animals, 3,137 ROIs). Thus, BrS-mAb enhanced microglial recruitment to plaques compared to mAb, despite a 4-fold lower dose.

**Figure 3.**
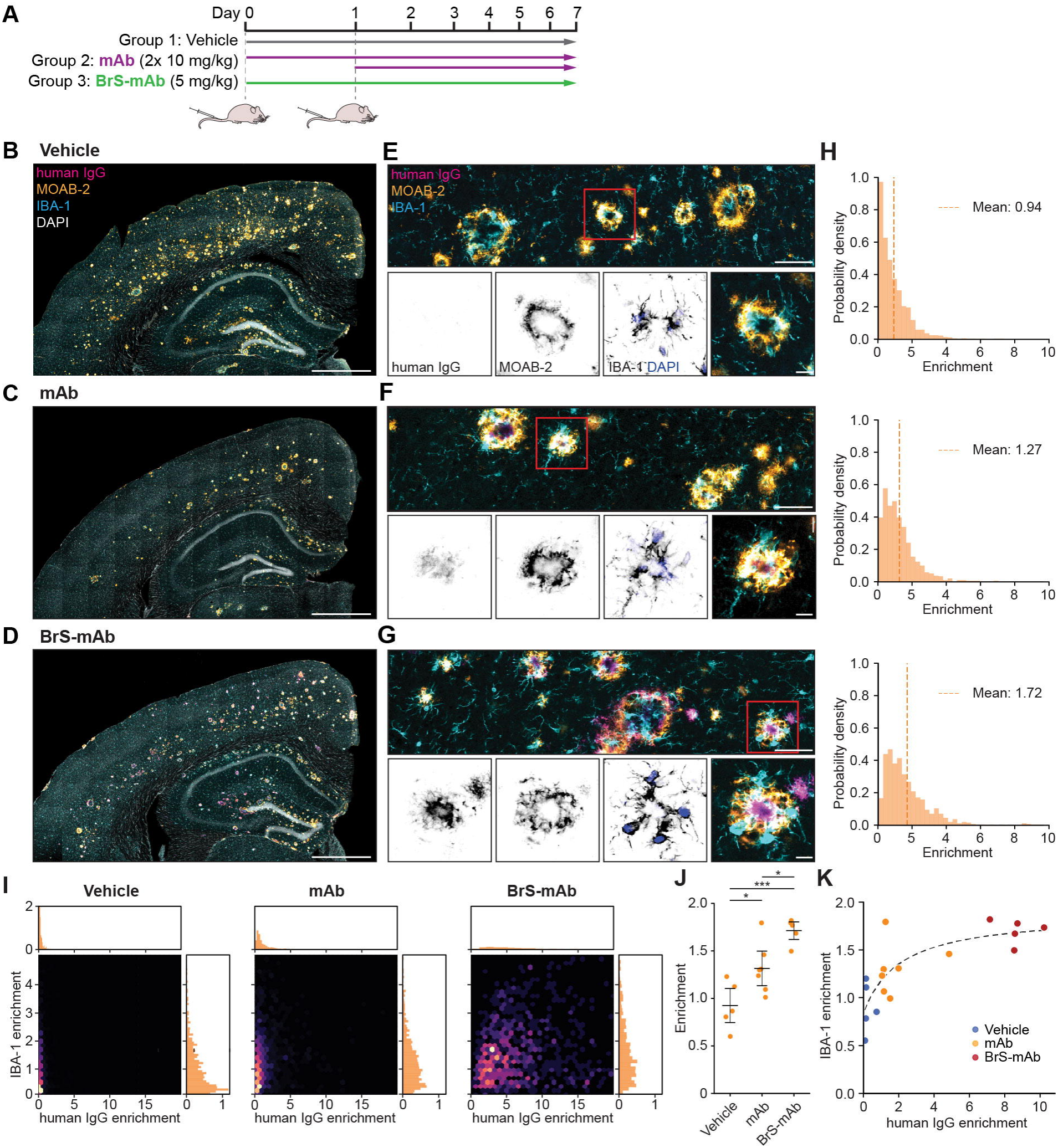
TfR-shuttling enhances microglia recruitment to amyloid-β plaques. (**A**) Schematic of experimental workflow of mAb and BrS-mAb administration in humanized TfRxAPPSL mice. (**B-G**) Representative single-plane images (B-D) and zooms (E-G) of mouse brain sections stained for amyloid plaques (MOAB-2), microglia (IBA-1), cell nuclei (DAPI) and human IgG, in animals treated with vehicle (B, E), mAb (C, F), or BrS-mAb (D, G). (**H**) Distribution of IBA-1 intensity per plaque, pooled across all animals per condition. (**I**) Two-dimensional histograms of IBA-1 versus human IgG intensities per plaque. (**J**) Average of IBA-1 enrichment at plaques per animal (N=5-7 animals per group). Statistical testing: Linear mixed-effects model (vehicle vs mAb p = 0.017; vehicle vs BrS-mAb p = 2×10^-4^; mAb vs BrS-mAb p = 0.017; Holm-adjusted; 5/7/5 animals, 3,137 ROIs). * p < 0.05, *** p < 0.001. (K) Graph of IBA-1 versus human IgG plaque enrichment, fitted with a saturating growth function with offset (y = a + b*x/(x+c) a = 0.83, b = 1.05, c = 2.02). Scalebars: Panels B-D: 1 mm, Panels E-G: 50 μm, 10 μm (zoom-in).

To examine the relation between bound antibody and microglial response, we plotted IBA-1 against human IgG enrichment, as analyzed on individual plaques. This revealed that higher human IgG levels were associated with higher IBA-1 levels (Figure 3I). When plotting these two parameters averaged per animal, we found that this relationship was not linear. Indeed, a saturating function with offset, which accounts for baseline IBA-1 signal, described these data better than a linear function with offset (R^2^, linear = 0.56, saturating = 0.65)( Supplementary Figure 4). This indicates that the microglial response approaches a plateau at the enrichment levels reached by BrS-mAb.

To visualize how microglia engage with BrS-mAb-decorated plaque material, we stained sections from BrS-mAb-treated mice for Aβ (MOAB-2), human IgG, IBA-1 and the endolysosomal marker CD68. High-resolution volumetric imaging showed microglial processes extending through the plaque corona into the dense core, with Aβ- and human IgG-positive material located within CD68-positive compartments inside microglia (Figure 4A–C, Supplemental Figure 5, Movie S5-6). To resolve these structures at higher resolution, we combined ExM with total-protein labelling (NHS ester), which allowed us to image plaque-associated cells in their tissue context in three dimensions and at nanoscale resolution. In these cells, Aβ- and human IgG-positive structures were found within protein-dense vesicles (Figure 4D–E, Supplemental Figure 6, Movie S7-8). Together, these results show that BrS-mAb-decorated plaque material is internalized by microglia and targeted to lysosomal structures.

**Figure 4.**
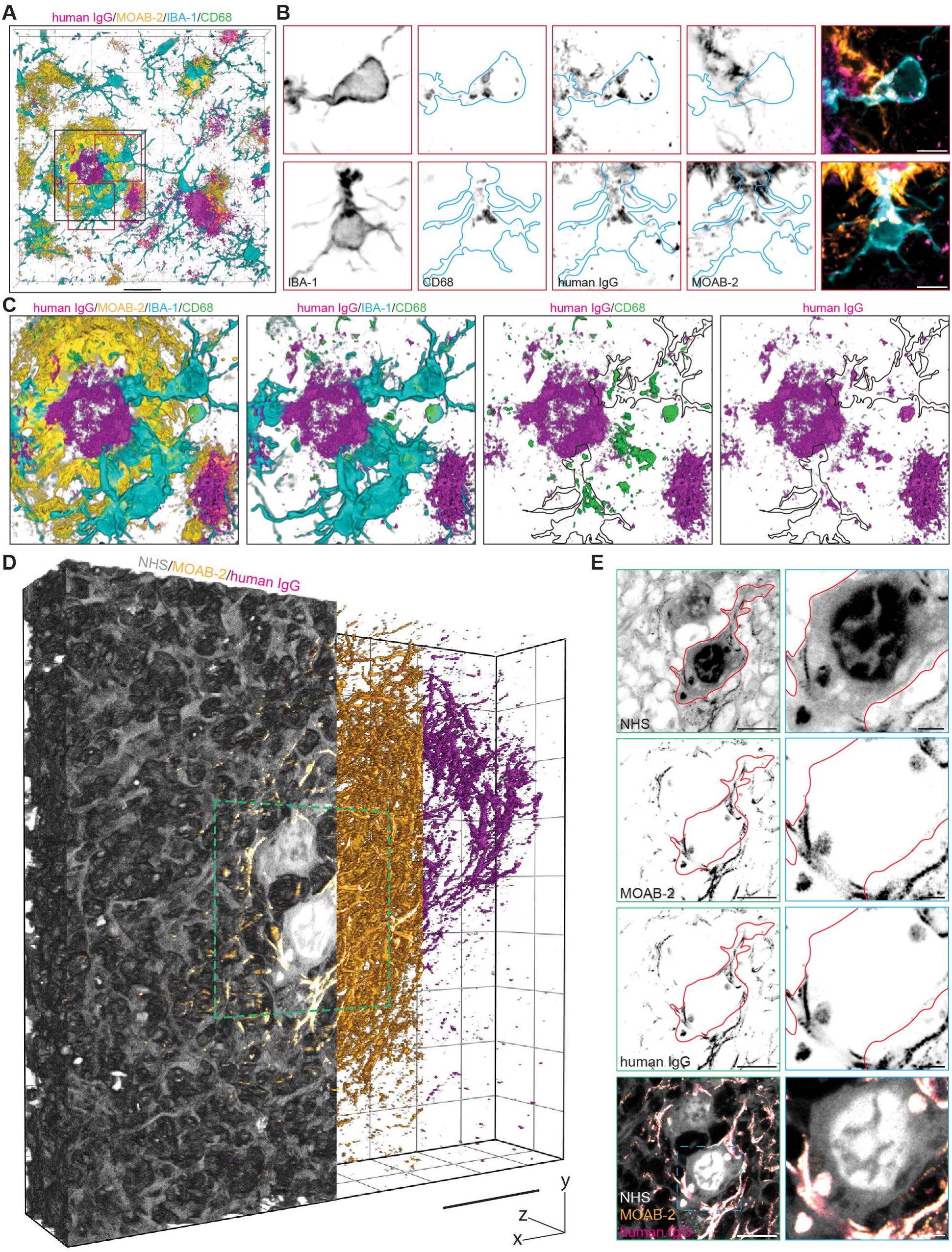
BrS-mAb triggers microglial phagocytosis of amyloid-β plaques. (**A-C**) 3D renders (A, C) and single-plane zooms (B) of brain parenchyma in BrS-mAb-treated mouse, stained for MOAB-2, IBA-1, CD68, and human IgG, showing colocalization of BrS-mAb and MOAB-2 with CD68-positive structures within microglia. (**D**) 3D render of fourfold expanded brain tissue in BrS-mAb-treated mouse, stained for MOAB-2, human IgG and total-protein content (NHS). (**E**) Zooms of plaque-associated cells showing colocalized BrS-mAb and MOAB-2 inside protein-dense structures. Scalebars: Panel A: 20 μm, Panel B: 5 μm, Panel D: 10 μm E: 4 μm (left), 1 μm (right). Scalebars in Panels D-E are expansion-adjusted.

Here we used a 2 + 1 bispecific molecule combining a bivalent anti-amyloid antibody with a monovalent binder to the apical TfR domain (BrS-mAb) [7, 12] to study how TfR-mediated transcytosis across the BBB impacts target engagement with Aβ plaques. We demonstrate that TfR-shuttling redirects an anti-amyloid mAb from perivascular regions toward parenchymal plaques and enhances recruitment of microglia. The molecular format, binding affinity and target epitope of BrS-mAb are comparable to that of trontinemab [13]. One possible explanation for the low ARIA incidence observed for trontinemab [9] could arise from the reduced engagement with vascular amyloid. Such redistribution was recently also reported for a TfR-based transport vehicle with a different format and affinity to TfR [10]. Importantly, we show here that increased plaque enrichment occurred at a lower dose of BrS-mAb compared to mAb. Thus, TfR-mediated shuttling alters the biodistribution of antibodies and results in a 20-fold improvement in amyloid plaque engagement.

We found that BrS-mAb plaque enrichment was associated with increased microglia recruitment. Microglia activation by the antibody Fc region triggers phagocytosis of Aβ [18, 19]. Indeed, Aβ and BrS-mAb colocalized within CD68-positive vesicles in microglia. Therefore, increased microglia recruitment could underlie the rapid amyloid removal reported for Trontinemab despite the lower doses compared to conventional anti-amyloids [8, 9, 20]. Surprisingly, however, microglia engagement did not increase linearly with the amount of antibody in individual plaques. The saturation of microglia recruitment that we observed suggests there may be an upper-bound after which increasing the dose of TfR-shuttled anti-amyloids will lead to diminishing improvements in plaque clearance.

Our imaging approaches across scales allowed us to detect target engagement down to the level of individual Aβ fibrils. This revealed that TfR-shuttling does not qualitatively alter Aβ plaque binding, consistent with previous results [13], and furthermore demonstrated that target engagement is conserved at the micro- and nanoscale. In future work, this imaging approach can be extended to profile the binding of mAbs targeting different Aβ species [21] directly in tissue. Thus, our work highlights how multiscale imaging can illuminate the mode of action of next-generation therapeutic agents.

## Acknowledgements

We thank Nadine Stokar and Jeroen Hoozemans for valuable feedback. This work was funded by the Roche Access to Distinguished Scientists (ROADS) Program. Additional funding came from the Dutch Research Council via VICI grant VI.C.212.062 (https://doi.org/10.61686/ADQTO35499) to L.C.K.

## Declaration of generative AI and AI-assisted technologies

During the preparation of this work, the authors used Claude Science to set up data analysis. Furthermore, Claude was used to improve language. After using this tool or service, the authors reviewed and edited the content as needed and take full responsibility for the content of the publication.

## Author contributions

Antibody design and production: J.N.; In-vivo study design: N.J., U.L.; Mice breeding and in-life experiments: S.B.; Light-sheet microscopy: A.-K. W., N.O.’B.; Brain handling, staining and expansion: A.K.S., M.M.C.; Confocal and STED microscopy: A.K.S.; Data analysis: N.J., U.L., I.S., E.A.K., A.K.S.; Creating reagents: J.N., U.L.; Manuscript writing: A.K.S., R.V., L.K.; Conceptualization: R.V., L.K.; Funding acquisition: R.V., L.K.; Supervision: R.V., L.K.

## Material availability

Requests for reagents should be addressed to Roche to.

## MATERIAL AND METHODS

### Key resources table

| **REAGENT or RESOURCE** | **SOURCE** | **IDENTIFIER** |
|---|---|---|
| **Antibodies** |  |  |
| Amyloid beta 40/42 antibody (mouse, IgG2b) | Biosensis | M-1586-100 |
| CD68 antibody (rat, IgG2a) | BioRad | MCA1957T |
| IBA1 Antibody (rabbit) | Thermo Fisher | MA5-41239 |
| IBA1 Antibody (rabbit) | Thermo Fisher | PA5-27436 |
| AffiniPure® F(ab')<sub>2</sub> Fragment Donkey Anti-Human IgG (H+L) | Jackson ImmunoResearch | 709-006-149 |
| Anti-Mouse IgG2b Alexa 488 secondary antibody | Thermo Fisher Scientific | A-21141 |
| Anti-Mouse IgG2b Alexa 594 secondary antibody | Thermo Fisher Scientific | A-21145 |
| Anti-Rat Alexa 594 secondary antibody | Thermo Fisher Scientific | A-11007 |
| Anti-Rabbit Alexa 594 secondary antibody | Thermo Fisher Scientific | A-11037 |
| Anti-Rabbit Alexa 405+ secondary antibody | Thermo Fisher Scientific | A-48254 |
| Anti-Human Alexa 647 secondary antibody | Thermo Fisher Scientific | A-21445 |
| Anti-Donkey DyLight 650 secondary antibody | Thermo Fisher Scientific | SA5-10065 |
| **Chemicals, materials, peptides, and recombinant proteins** |  |  |
| Acrylamide | Merck | A4058 |
| Acrylic acid | Fisher Scientific NL | 164252500 |
| Agarose | Merck | A9539 |
| Ammonium persulfate (APS) | Merck | A3678 |
| Bovine Serum Albumin (BSA) | Carl Roth | 8076.3 |
| Chow | Kliba Nafag | 3436 |
| Dichloromethane (DCM) | Supelco | 1006682500 |
| Dow Corning high-vacuum silicone | Merck | Z273554-1EA |
| Dulbecco’s Phosphate Buffered Saline (PBS)(10x) | Capricorn Scientific | PBS-10XA |
| Methanol (MeOH) | Merck Millipore | 1060092511 |
| N,N′-Methylenebisacrylamide (BIS) solution | Merck | M1533 |
| Normal Donkey Serum (NDS) | Abcam | ab7475 |
| Normal Goat Serum (NGS) | Abcam | ab7481 |
| Paraformaldehyde 16% w/v (PFA) | Fisher Scientific NL | 28908 |
| Poly-L-lysine | Merck | P8920 |
| ProLong™ Diamond Antifade Mountant | Fisher Scientific | P36970 |
| Sodium dodecyl sulfate 20% solution (SDS) | Merck | 05030-1L-F |
| Sodium hydroxide (NaOH) | Merck | 901915 |
| TEMED | Bio Rad | 1610801 |
| Tris | VWR Chemicals | 28811.295 |
| 4-Hydroxy-TEMPO (4-HT) | Merck | 176141 |
| Attofluor Cell Chamber | Fisher Scientific | NL A7816 |
| Cover Glasses, #0 Thickness, 22 x 22 mm | Thorlabs | CG00C2 |
| Coverslip 25 mm N1.5 Round | VWR Avantor | 631-0172 |
| **Experimental models: Organisms/strains** |  |  |
| humanized TfRxAPP<sup>SL</sup> mouse | Hoffmann - La Roche AG |  |
| **Software and algorithms** |  |  |
| Fiji | v1.54r |  |
| Arivis VISION4D | v3.5.0 |  |
| iMSPECTOR/LiGHTBOX | v2025.10.2267 |  |
| Python | v3.11 |  |
| Zen | v3.10 |  |
| R | v4.5.3 |  |
| ATrousJ | v0.0.1 |  |
| BigScopeScatter | v0.0.2 |  |
| BigStitcher | v2.6.1 |  |
| BigVolumeBrowser | v0.2.3 |  |

### Expression, purification and fluorophore labeling of antibodies

A modified variant of Gantenerumab [22], binding with high affinity to aggregated amyloid-beta was used as a human IgG1 or an IgG1 with an anti-human transferrin receptor cross-Fab attached to the Fc C-terminus [13]. Antibodies were expressed either by CHOExpi transient transfection by an external partner or using a stable CHO pool generated in house. Supernatants were purified by stepwise MabSelectSure Protein A affinity chromatography, ion-exchange and size exclusion chromatography (SEC), followed by analytical characterization using SEC, capillary electrophoresis and mass spectrometry. Binding to amyloid-beta and human transferrin receptor was confirmed by surface plasmon resonance analysis. Antibodies were labeled using lysine-directed conjugation of N-hydroxysuccinimide-activated Alexa dyes AF647 or AF750, respectively, to obtain fluorophore-to-antibody ratios of 3 to 3.5, followed by SEC purification.

### Mouse lines and animal care

AppSL70 mice [23] were crossed with a constitutive, partially humanized *tfrc* knock-in line on a C57BL/6N background to generate huTfR^HOM^ x AppSL70^CAR^ mice [24, 25]. In the humanized allele, the genomic region corresponding to mouse TfR residues I192–E385, spanning exons 5–10, was replaced with the orthologous human sequence. The allele additionally contains R325Q in the human-derived sequence and L414W, A416P, V418del, R572T and L573M in the retained mouse sequence, and is expressed under the control of the endogenous mouse *tfrc* promoter. All animal procedures were performed in strict adherence to the Swiss federal regulations on animal protection and approved by the appropriate governmental authorities, to the rules of the AAALAC and with the explicit approval of the local veterinary authority (permission number 1902). Mice had access to prefiltered sterile water and standard mouse chow ad libitum, and they were housed under a 12-hour light-dark cycle.

### Mouse experiments for tissue clearing and light-sheet microscopy

The experimental cohort consisted of 8 months old huTfR^HOM^ x AppSL70^CAR^ mice. Only female animals (n=10) were used across all experiments. After a minimum of 7 days of acclimatization to the animal facility, mice were acutely treated via intravenous tail-vein injection with either vehicle (PBS, 250 mM Arginine pH 7.4), mAb-AF750, BrS-mAb-AF647 or both mAb-AF750 and BrS-mAb-AF647 at an injection volume of 5 ml/kg body weight (bw).

mAb-AF750 was dosed on day 0 at 16 mg/kg bw, BrS-mAb-AF647 was dosed on day 2 at 2.8 mg/kg bw. Necropsy was performed on day 3 after mice were deeply anesthetized with a single intraperitoneal injection of pentobarbital (150 mg/kg bw, diluted in 0.9% (w/v) NaCl, with an injection volume of 10 ml/kg bw). Once the animals were deeply anesthetized, the mice were transcardially perfused (pumping rate: 1.5 ml/min) with cold 1x PBS with 10 IU heparin. The dissected brains were postfixed in cold 4% PFA overnight, before transferring to PBS + 0.05% ProClin 300 (Sulpelco).

### Mouse experiments for immunohistochemistry and expansion microscopy

The experimental cohort consisted of huTfR^HOM^ x AppSL70^CAR^ mice aged between 10-11 months. Only male animals (n=5-7 per group) were used across all experiments. After a minimum of 7 days of acclimatization to the animal facility, mice were acutely treated via intravenous tail-vein injection with either vehicle (20 mM Histidine, 140 mM NaCl, pH 6.0), mAb or BrS-mAb at an injection volume of 5 ml/kg body weight (bw). BrS-mAb was dosed once on day 0 at 5 mg/kg bw, mAb was dosed on day 0 and day 1 at 10 mg/kg bw. Necropsy was performed on day 7 after mice were deeply anesthetized with a single intraperitoneal injection of pentobarbital (150 mg/kg bw, diluted in 0.9% (w/v) NaCl, with an injection volume of 10 ml/kg bw). Once the animals were deeply anesthetized, the mice were transcardially perfused (pumping rate: 2 ml/min) with cold 1x PBS, followed by 10 ml of fresh 4% (w/v) PFA. The right hemisphere was dissected and postfixed in cold 4% PFA overnight, before transferring to PBS + 0.02% NaN_3_.

### 3D whole-brain imaging

Clearing of whole-brains was performed as previously described [26]. The brains were manually dehydrated with methanol (MeOH), and delipidated with dichloromethane (DCM). They were dehydrated at RT with gentle agitation in the dark at 20%, 40%, 60%, 80% and 100% methanol (v/v, diluted with dH2O, 1.5 h each) and again in fresh 100% methanol overnight at 4°C. Delipidation was carried out in 66% (v/v) DCM and 33% MeOH for 5 h at RT with gentle agitation and specimens were briefly washed in 100% DCM for 15 minutes before immersion in dibenzyl ether (Merck Millipore 33630) until fully cleared.

3D whole-brain imaging was conducted using an Ultramicroscope Blaze (Miltenyi Biotec), equipped with an edge 4.2 sCMOS (2048 x 2048 active pixels, pixel size 6.5 µm) camera (PCO Instruments). A supercontinuum white light laser SUPERK extreme EXR-20 (NKT Photonics) with a maximal power output of 2 W was applied combined with optical bandpass filters for fluorescence excitation and emission detection as a light source. The general anatomy of the brains was acquired at 520(40)nm> 572(23)nm, BrS-mAb-AF647 was detected at 630(30)nm > 680(30)nm, and mAb-AF750 was detected at 740(40)nm > 824(55)nm.

### Visualization and voxel analysis of 3D light-sheet data

The colocalization analysis of mAb-AF750 and BrS-mAb-AF647 in whole-brain light-sheet data was performed in Fiji using plugins specified below. First, first we corrected chromatic aberrations between the two channels in the BigStitcher plugin using multiple abundant bright puncta overlapping in both channels as reference “interest points”. Using Difference-of-Gaussian with a standard deviation of approximately 2 voxels (20 µm) we detected and localized with sub-voxel precision intensity peaks per channel (∼70000 peaks for the mAb-AF750 channel and ∼20000 for the BrS-mAb-AF647). The interest points between the two channels were matched using the RANSAC algorithm, finding ∼3000 corresponding inlier pairs with an average error of 0.3 voxel (3 µm). Next,, we kept mAb-AF750 as the reference and used interest point pairs to register BrS-mAb-AF647 first using single affine/scaling transform and then non-rigid grid interpolation to correct remaining local deformations between channels. The registered volumetric dataset was used to build fluorescence 2D scatter plot (cytofluorogram) using BigScopeScatter plugin. The natural logarithm of voxel intensity was calculated and used to build a 2D histogram with equidistant bins in logarithmic scale (Figure 1E). Using the same plugin, we reconstructed volumetric images containing only voxels with intensity values within the specific 2D ROIs (Clusters A, B, and C) drawn on the 2D scatter plot (Figure 1E-F, Movie S1).

The calculation of fluorescence fractions in Regions B and C for BrS-mAb-AF647 and mAb-AF750 was performed with correction for non-specific background signal (Supplementary Figure 1). As can be seen from Figure 1E and Supplementary Figure 1A, Cluster A contains two clearly visible peaks. The lower peak comes from the voxels outside of the brain region and corresponds to the camera dark background signal (Supplementary Figure 1B). Its values were the same for both channels and for all imaged brain samples. The value of the higher peak (Supplementary Figure 1C) corresponds to the channel-specific auto fluorescence added to the non-specific antibody signal inside the brain. We extracted the two channel volume corresponding to the area around this peak in the 2D scatterplot (Supplementary Figure 1C) and used per-channel histograms to detect the mode of each distribution. These estimates of the non-specific background were subtracted from each non-zero voxel of Clusters B and C. After correction, the integrated intensity over each channel and region was calculated, added, and normalized for the plot shown in Figure 1G. The 3D dataset view (Figure 1B) and colocalization volumetric decomposition movie (Movie S1) were rendered using maximum intensity projection in BigVolumeBrowser plugin.

### Immunohistochemistry

Fixed brains were washed three times for 30 minutes with PBS at room temperature (RT) to wash out NaN_3_ prior to sectioning. Thereafter, brains were embedded into 5% agarose and cut coronally into 75-µm thick sections using a vibratome (Leica VT1000 S). After cutting, fixed brain sections were stored in PBS at 4 °C until further usage. For immunohistochemistry, sections were incubated in a blocking solution of 2% BSA + 2% NGS + 1% NDS + 0.1% TX100 for 1h at RT with gentle shaking. Then sections were incubated with primary antibody (1:250 dilution) in the same solution for 24h at 4 °C with gentle shaking. Next, sections were washed three times for 15 min with PBS + 0.1% Triton X-100 at RT, followed by secondary antibody incubation (1:500 dilution) in 2% BSA + 2% NGS + 1% NDS + 0.1% TX100 for 2h at RT with gentle shaking. Human IgG, IBA-1, and MOAB-2, were labelled with AF647, AF594, and AF488, respectively, and DAPI was added to secondary antibody incubations at 1:200 dilution. Sections were again washed 3 × 15 min with PBS + 0.1% Triton X-100, mounted onto positively charged slides, and cover slipped with Prolong Diamond antifade mounting medium.

### Airyscan microscopy of stained brain sections

Imaging of stained vibratome sections was performed on a Zeiss LSM980 Airyscan 2 microscope. Brain areas encompassing cortex and hippocampi were acquired on a 20x air (Figure 1–3) or a 40x water-immersion objective (Figure 4), at a lateral pixel size of 100 or 50 nm, respectively. For excitation, 639 nm, 561 nm, 488 nm, 405 nm solid-state laser lines were used. For detection of individual fluorophores, 655-735 nm, 573-627 nm, 495-548 nm, and 420-480 nm bandpass filters were used, respectively. Airyscan microscopy was performed in SR-4Y mode, with unidirectional scanning. Raw Airyscan images underwent pixel re-assignment and deconvolution using Zen software (v3.10).

### Analysis of human IgG and IBA-1 signal in stained brain sections

Airyscan processed images composed of anti-mAb, IBA-1, MOAB-2, and DAPI channels were downscaled prior to further processing in Fiji (v1.54r). First, masks including cortex and hippocampal regions were drawn manually, based on the DAPI signal. Next, the MOAB-2 channel was subjected to Wavelet filtering and decomposed into 5 scales of decreasing spatial frequency content, using the ATrousJ Filter plugin. Of these scales, the last three were summed up. The summed image was subjected to thresholding and particle detection. Detected particles were manually curated to yield final plaque regions of interest (ROIs). For each plaque ROI, a local background value was computed by measuring the median pixel intensity within a 15-pixel-wide annular region concentric with the bounding circle of the ROI (Supplementary Figure 2). Pixels overlapping with adjacent plaque ROIs were excluded from each annular background region. Next, a background-corrected enrichment *E* was defined from the background intensity *B* and signal intensity *I* for each ROI and channel (human IgG, IBA-1) as *E* = (*I*− *B*)/*B.* ROIs whose background-corrected value did not exceed background were excluded, since a signal at or below its own background carries no interpretable magnitude on a ratio scale. Doing so, we removed 139 ROIs for human IgG (4.4%) and 57 ROIs (1.8%) for IBA-1 channels, respectively, leaving 3055 and 3137 ROIs respectively (63–300 per animal, median 178, for human IgG, 63–321 ROIs per animal, median 175, for IBA-1). Because ROIs were nested within animals, we tested differences in human IgG and IBA-1 enrichment between treatment groups (vehicle, mAb, BrS-mAb) using a linear mixed-effects model on individual plaque ROIs pooled per group (statsmodels 0.15.0, scipy 1.17.1, numpy 2.4.6, pandas 2.3.3). The treatment group was set as a fixed effect and animal as a random intercept, fitted by restricted maximum likelihood (Python, statsmodels v0.15.0). Plaque ROI was treated as an index and not used as a model term. Because treatment group was a between-animal factor, statistical inference was done on animal-level degrees of freedom (df = 17 − 3 = 14, 17 animals across three groups). Pairwise group contrasts were constructed from the fixed-effect covariance matrix and referred to a t distribution on 14 df and the omnibus test of any group difference referred to F(2, 14). The three pairwise contrasts within each outcome (Vehicle - mAb, Vehicle – BrS-mAb, mAb – BrS-mAb) formed one family and were corrected by the Holm step-down procedure in R (4.5.3, lme4). Results are reported as estimated differences, or fold changes, with Holm-adjusted p-values. All tests were two-sided with alpha = 0.05.

Curve fitting on per-animal average values of human IgG and IBA-1 enrichment in plaques was performed with custom python scripts (statsmodels 0.15.0). We modelled the data with a linear fit (*y* = *a + b*x*) and a saturating function (*y* = *a* + *b*\**x*/(*c* + *x*)), where *a* denotes an offset that accounts for baseline IBA-1 enrichment at plaques (Supplementary Figure 4A-C). We compared the goodness of both fits using residual sum of squares (RSS), root mean square error (RMSE), residual standard error (residual SE), coefficient of determination (R^2^), and Akaike information criterium with correction for small sample sizes (AICc) (Supplementary Figure 4D).

### Radial intensity analysis within plaque areas

To analyze the radial distribution of anti-mAb signal in plaque ROIs (Figure 2A-D), we used a custom ImageJ script described previously [27]. In brief, to build a radial intensity distribution from plaque edge to center, plaque ROI contours were shrunken pixel by pixel, while measuring ROI area and integrated human IgG fluorescence intensity in each iteration. Next, we divided the integrated fluorescence intensity per contour iteration but the cumulative fluorescence in the plaque area. In this way, we obtained a radial intensity fraction corresponding to each contour area, which summed up yielded the total fluorescence per plaque ROI (assuming the plaque ROI is roughly circular). Next, fluorescence intensity fractions per pixel iteration were interpolated into 100 bins, yielding a relative, radial fluorescence intensity distribution. Lastly, we used a custom Python script to plot radial intensity profiles and calculate radii at which 50% of total fluorescence was reached (*r*_50_) per profile. Since *r*_50_ values per plaque were nested within animals, we again performed statistical testing using a linear mixel-effects model. The treatment group was set as a fixed effect and animal as a random intercept, fitted by restricted maximum likelihood (Python, statsmodels v0.15.0). Analogously, treatment group was considered a between-animal factor. Thus, statistical inference was done on animal-level degrees of freedom (df = 12 - 2 = 10, 12 animals across two groups). A Pairwise group contrast was constructed from the fixed-effect covariance matrix and referred to a t distribution on 10 df and the omnibus test of any group difference referred to F(1, 10). The pairwise contrast (mAb – BrS-mAb) was corrected by the Holm step-down procedure (R, 4.5.3, lme4) in a two two-sided fashion with alpha = 0.05.

### Expansion microscopy

For expansion microscopy, vibratome sections were incubated with anchoring solution (1.2% w/v formaldehyde (FA) and 3% w/v acrylamide (AA)) overnight at 37°C in a humidified chamber. Anchored sections were incubated with inactive U-ExM (19% (w/v) sodium acrylate, 10% (w/v) acrylamide, and 0.1% (w/v) BIS in 1xPBS) solution [28] for 60 minutes on ice and gentle shaking. Sodium acrylate was synthetized by neutralizing acrylic acid with NaOH to pH of 7.5-7.8, as described previously [29]. The sections were next pre-incubated with activated U-ExM gelation solution (0.2% (w/v) APS, 0.2% (w/v) TEMED, 0.01% (w/v) 4-HT) for 30 mins on ice and gentle shaking. Hereafter, tissue sections were laid out on a microscopy slide between two square #0 coverslips (Thorlabs) adhered to the slide with vacuum grease. 1-2 drops of gelation solution were placed onto the tissue slice and a third square #0 coverslip was placed on top of the slice, immobilized with vacuum grease on the two other coverslips to form the gelation chamber. The gelation chamber was placed in a humidified container and transferred to 37°C for 1.5h. After gelation, the gel surrounding the tissue was trimmed and gel width as well as length were documented. The trimmed gel was in a glass container, filled with pre-warmed disruption buffer containing 14% (w/v/) SDS, 500 mM NaCl and 300 mM Tris, pH 8.8. The container was placed for 1 h at 126°C in an autoclave. After disruption, gels were washed three times for at least 30 minutes in MQ, until full expansion was reached. Hereafter, gel width and length were measured again and divided by pre-disruption dimensions to yield the expansion factor. Next, gels were washed 2 × 30 minutes in PBS for post-expansion labelling or storage.

For post-expansion antibody labeling, gels were cut into smaller pieces and first incubated in a blocking solution of 2% (w/v/) BSA + 2% (w/v/) NGS + 1% (w/v/) NDS + 0.1% (v/v) TX100 for 3h at RT with gentle shaking. Then gels were incubated with primary antibody (1:250 dilution) in the same solution for 48h at 4°C with gentle shaking. Next, gels were washed 3 × 30 min with PBS + 0.1% Triton X-100 at RT, followed by secondary antibody incubation (1:500 dilution) in 2% BSA + 2% NGS + 1% NDS + 0.1% TX100 for 24h at 4°C with gentle shaking. Human IgG and MOAB-2 were labelled with DyLight 650 and AF594, respectively. Next, gels were washed 3 × 30 min with PBS + 0.1% Triton X-100. After antibody stainings, gels were incubated with 30 µg/ml NHS ester conjugated to ATTO488 (ATTO-TEC) for 2h at RT for total proteome labelling. Hereafter, gels were washed 3 × 30 min with PBS + 0.1% Triton X-100 and expanded in MQ prior to imaging. Expansion factors were measured by dividing gel width after full MQ expansion by post-gelation dimensions (See Supplementary Figure 7)

### Airyscan microscopy of expanded brain sections

Imaging of expanded brain sections was performed on a Zeiss LSM980 Airyscan 2 microscope Expanded gel were mounted on poly-L-lysine-coated #1.5 coverslips for imaging.Plaque volumes were acquired on 40x/1.2 NA water-immersion objective. For excitation, 639 nm, 561 nm, and 488 nm, solid-state laser lines were used. For detection, 655-735 nm, 573-627 nm, and 495-548 nm, bandpass filters were used. Airyscan microscopy was performed in SR-4Y mode, with unidirectional scanning at a lateral pixel size of 50-60 nm and axial spacing of 180-190 nm, respectively. Raw Airyscan images underwent pixel re-assignment and deconvolution using Zen software (v3.10).

### Stimulated Emission Depletion (STED) microscopy of expanded brain sections (ExSTED)

Two-colour confocal and STED imaging of expanded sections from mAb- and BrS-mAb-treated mice was performed on an Abberior INFINITY LINE microscope built around an Olympus IX83 stand and controlled with LiGHTBOX (v2025.10.2267) software. Expanded hydrogels were immobilised on poly-L-lysine-coated #1.5 coverslips and imaged with a 40×/1.2 NA water-immersion objective. Human IgG (DyLight 650) and MOAB-2 (AF594) were excited with pulsed 640 nm and 561 nm solid-state lasers, respectively, synchronised at 40 MHz with a pulsed 775 nm depletion beam, shaped into a two-dimensional (xy) vortex. Fluorescence was collected on avalanche photodiodes through 650–725 nm and 570–625 nm RAINBOW filter windows with the pinhole set to 0.7 AU and time gates of 0.85–12 ns (DyLight 650) and 1.15–12 ns (AF594), relative to the excitation pulse. Channels were acquired line-sequentially, each STED line preceded by the corresponding confocal line. Images were acquired at 15 nm pixel size, with 10 µs pixel dwell time and four-fold line accumulation. Acquired images were deconvolved in LiGHTBOX software with a maximum-likelihood estimation. (MLE) algorithm with a theoretical PSF computed from the objective NA (1.2), immersion medium refractive index (1.33), and the excitation/emission wavelengths of used fluorophores, running over 5 iterations.

### Full width at half-maximum measurements

To measure fibril width, or specifically full width at half-maximum (FWHM), we first selected MOAB-2-stained structures in ExM and ExSTED images that were curvilinear and thin, unlike thicker or more reticular structures found mainly in plaque cores (Supplementary Figure 3B-C). On these selected structures, we made line plots with a thickness of 8 pixels. Next, we used custom Fiji and Python scripts to extract line profiles from the images, plot them, and measure their FWHM. Statistical differences FWHM values obtained from ExM and ExSTED images were probed using unpaired, two-sided t-tests with alpha = 0.05.

### Rendering of Airyscan images

Airyscan processed, multi-colour, 3D stacks were rendered using Arivis VISION4D software (v3.5.0) or the BigVolumeBrowser plugin for Fiji. 3D Render settings were set to “Volumetric”. For 3D images and videos, slight gamma adjustments (range: 0.7-2.2) were made.

## SUPPLEMENTARY FIGURES

**Supplementary Figure 1: Voxel analysis of volumetric whole-brain light-sheet data. (A-C)** Illustration of distinct background types found in 2D cytofluorograms, from 3D light-sheet imaging data. (**A**) Cluster A, low voxel intensities found in both mAb-AF750 and BrS-mAb-AF647. (**B**) Sub-cluster of voxels located in A corresponds to camera dark background outside of the brain region (**C**) Sub-cluster located A, corresponds to the channel-specific auto fluorescence signal inside the brain, used for normalization of voxel intensities in Clusters B and C. (**D**) Gallery of 2D histograms and Clusters (A, B, C) identified across all animals used. Scale bars: 1 mm

**Supplementary Figure 2: Pipeline for plaque identification and intensity analysis. (A-E)** Representation of analysis workflow used to derive fluorescence intensities and local background from plaque ROIs, exemplified on a brain section from the BrS-mAb cohort. (**A**) Raw Aβ plaque staining (MOAB-2). (**B**) Wavelet filtered MOAB-2 signal used for segmentation. (**C**) Plaque ROIs based on (B), overlayed with Wavelet filtered MOAB-2 signal. (**D**) Plaque ROIs overlayed with human IgG signal. (**E**) Human IgG signal overlaid annular rings of 15 pixel thickness, used for local background measurements per plaque. Scale bars: 200 μm.

**Supplementary Figure 3: Analysis of human IgG signal in plaque regions.** (**A**) Per-animal plot of radii at which radial profiles of anti-mAb signal reach 50% of total fluorescence, separated across mAb and BrS-mAb cohorts. Statistical testing: Linear mixed-effects model (mAb vs BrS-mAb p = 0.46; Holm-adjusted; 7/5 animals, 1161/925 ROIs). (**B-C**) Illustration of amyloid structures selected for FWHM analysis in ExM (left) and ExSTED (right) images. Red lines show lines used for analysis. Blue arrows mark structures larger than fibrils, excluded from analysis. (**D-E**) ExSTED images of MOAB-2 and human IgG stained structures shown in Figure 2, from mAb- and BrS-mAb-treated mice, respectively. From left to right: MOAB-2 channel; human IgG channel, merged image. Scale bars: Panel B: 1 μm, Panel C: 250 nm, Panel D-E: 100 nm. Scalebars are expansion-adjusted.

**Supplementary Figure 4: Modeling the relation between human IgG enrichment and IBA-1 enrichment across animal cohorts.** (**A-B**) Linear (A) and saturating functions (B) fitted to animal-level averages of human IgG and IBA-1 plaque-enrichment values, pooled across treatment conditions (Vehicle, mAb, BrS-mAb). (**C**) Fitted parameter values. (**D**) Comparison of goodness of fit between linear and saturating functions, based on residual sum of squares (RSS), root mean square error (RMSE), residual standard error (residual SE), coefficient of determination (R^2^), and Akaike information criterium with correction for small sample sizes (AICc). Better model performance per test is shown in bold.

**Supplementary Figure 5: Volumetric render of plaque microenvironment.** This figure corresponds to Figure 4A. 3D render of brain parenchyma in BrS-mAb-treated mouse, stained for MOAB-2, IBA-1, CD68, and human IgG (anti-mAb). Scalebar: 20 μm.

**Supplementary Figure 6: Plaque microenvironment in expanded mouse brain.** This figure supplements Figure 4D,E. (**A**) 3D render of fourfold expanded brain tissue in BrS-mAb-treated mouse, stained for MOAB-2, human IgG (anti-mAb) and total-protein content (NHS). (**B**) Zooms of plaque-associated cells showing colocalized BrS-mAb and MOAB-2 inside protein-dense structures. Scalebars: Panel A: 10 μm, Panel B: 4 μm (left), 1 μm (right). Scalebars are expansion-adjusted.

**Supplementary Figure 7: Expansion Factors.** Table summarizing all the expansion factors measured for gels used and imaged for Figures 2, 4, and Supplementary Figure 6.

## SUPPLEMENTARY MOVIES

**Movie S1:** Decomposition of BrS-mAb-AF647 and mAb-AF750 channels in light-sheet data shown in Figure 1B-G.

**Movie S2:** Voxel decomposition of differential BrS-mAb-AF647 and mAb-AF750 signal enrichment in light-sheet data shown in Figure 1B-G.

**Movie S3:** Z-stack walkthrough of an amyloid plaque stained for human IgG and MOAB-2 in an expanded brain section from a BrS-mAb-treated mouse. Scalebar: 10 μm, (left), 1 μm, expansion-adjusted.

**Movie S4:** Volume render of Z-stack shown in movie S3.

**Movie S5**: Z-stack walkthrough of brain parenchyma in BrS-mAb-treated mouse, stained for MOAB-2, IBA-1, CD68, and human IgG, as shown in Figure 4A-C. Scalebar: 10 μm.

**Movie S6:** Volume render of Z-stack shown in movie S5.

**Movie S7:** Z-stack walkthrough of fourfold expanded brain tissue in BrS-mAb-treated mouse, stained for MOAB-2, human IgG (anti-mAb) and total-protein content (NHS). Scalebar: 10 μm, expansion-adjusted.

**Movie S8:** Volume render of Z-stack shown in movie S7.

