## Supplementary figures and images for "TfR-shuttling of Aβ antibodies enhances recruitment of microglia to parenchymal amyloid plaques"

### Figure S1

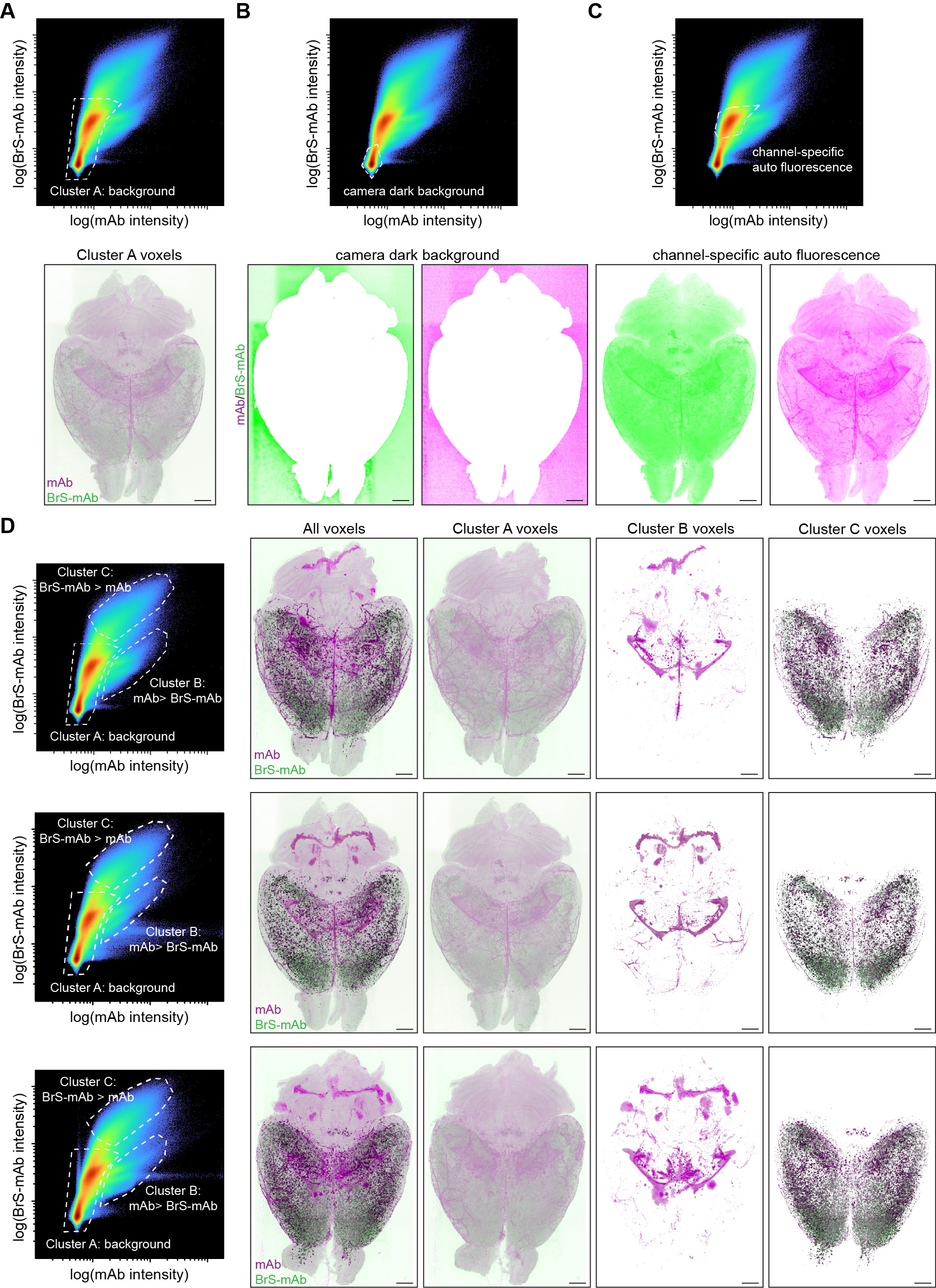

### Figure S2

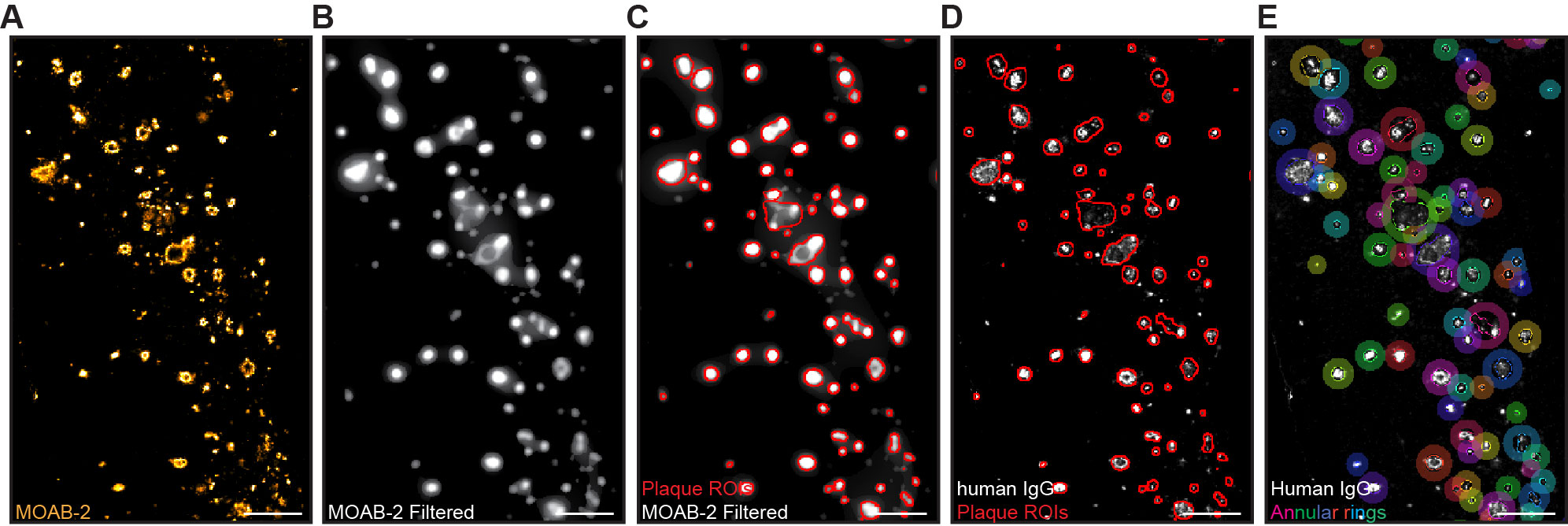

### Figure S3

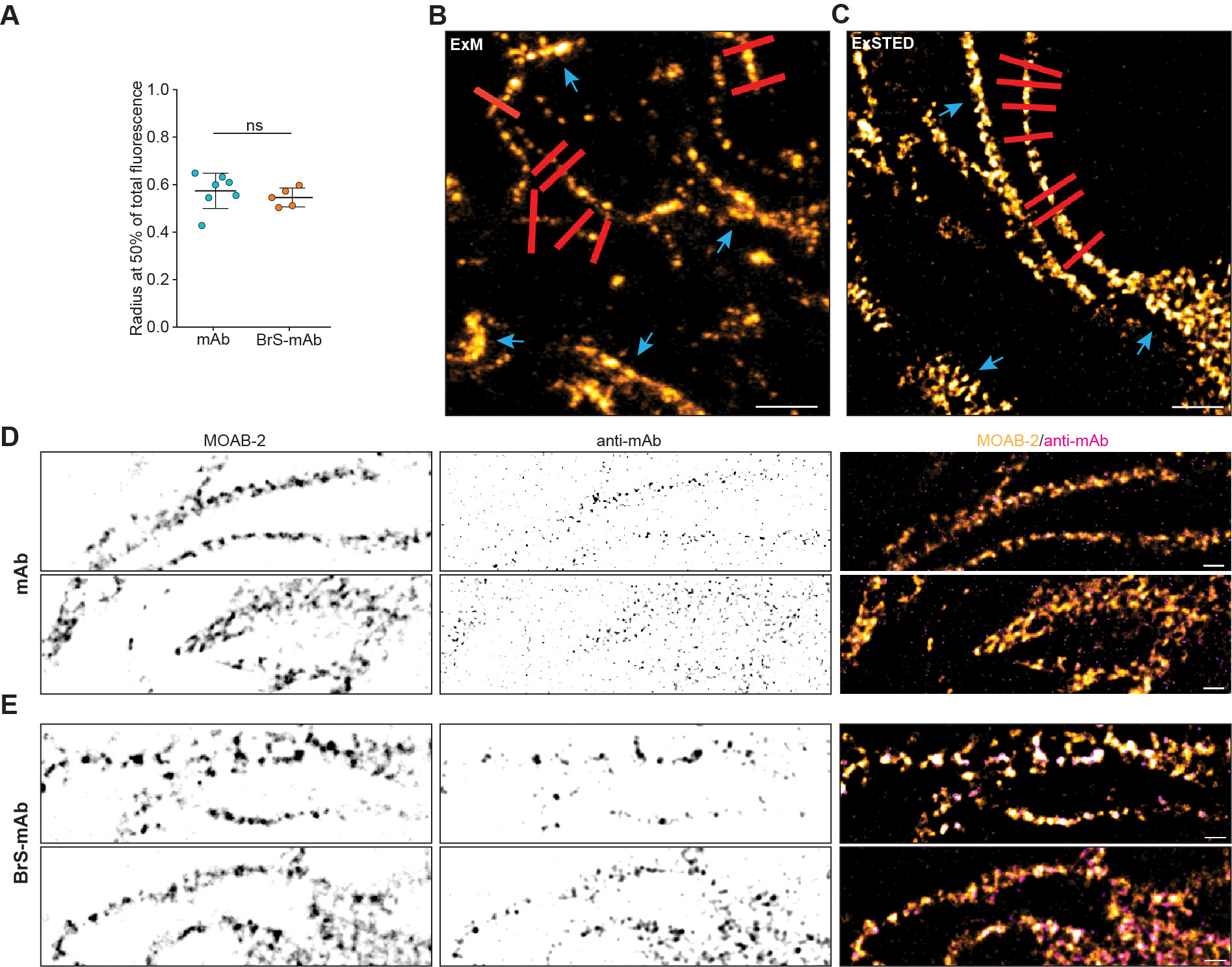

### Figure S4

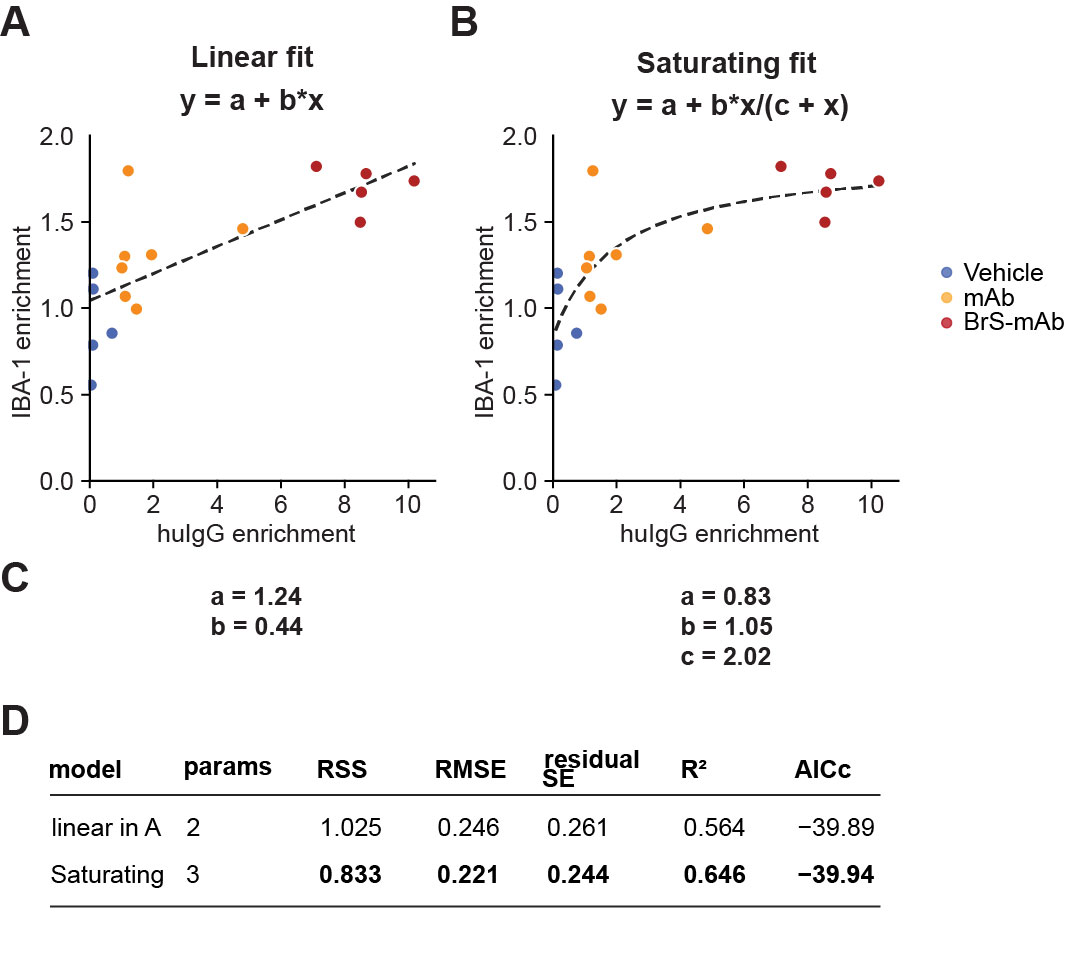

### Figure S5

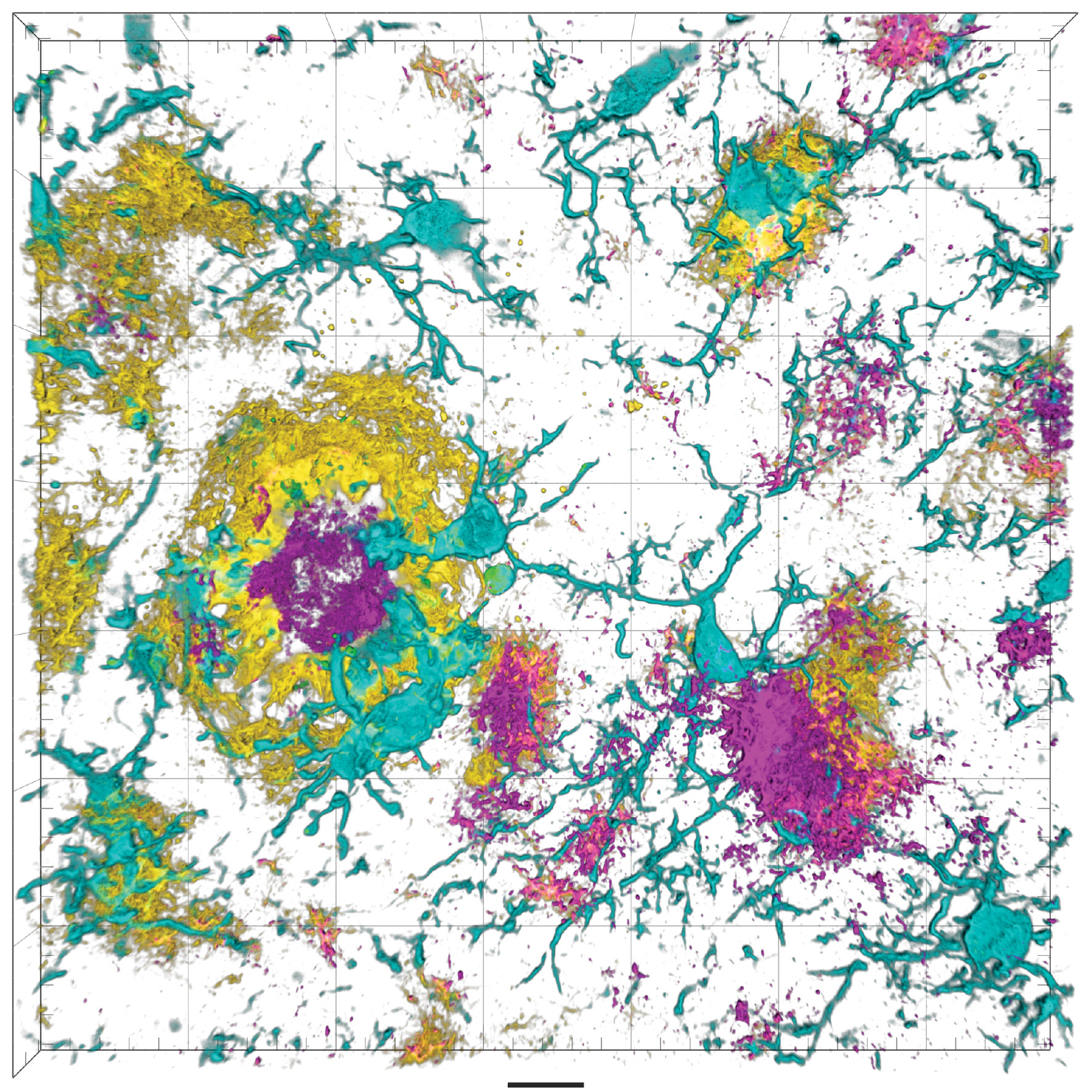

### Figure S6

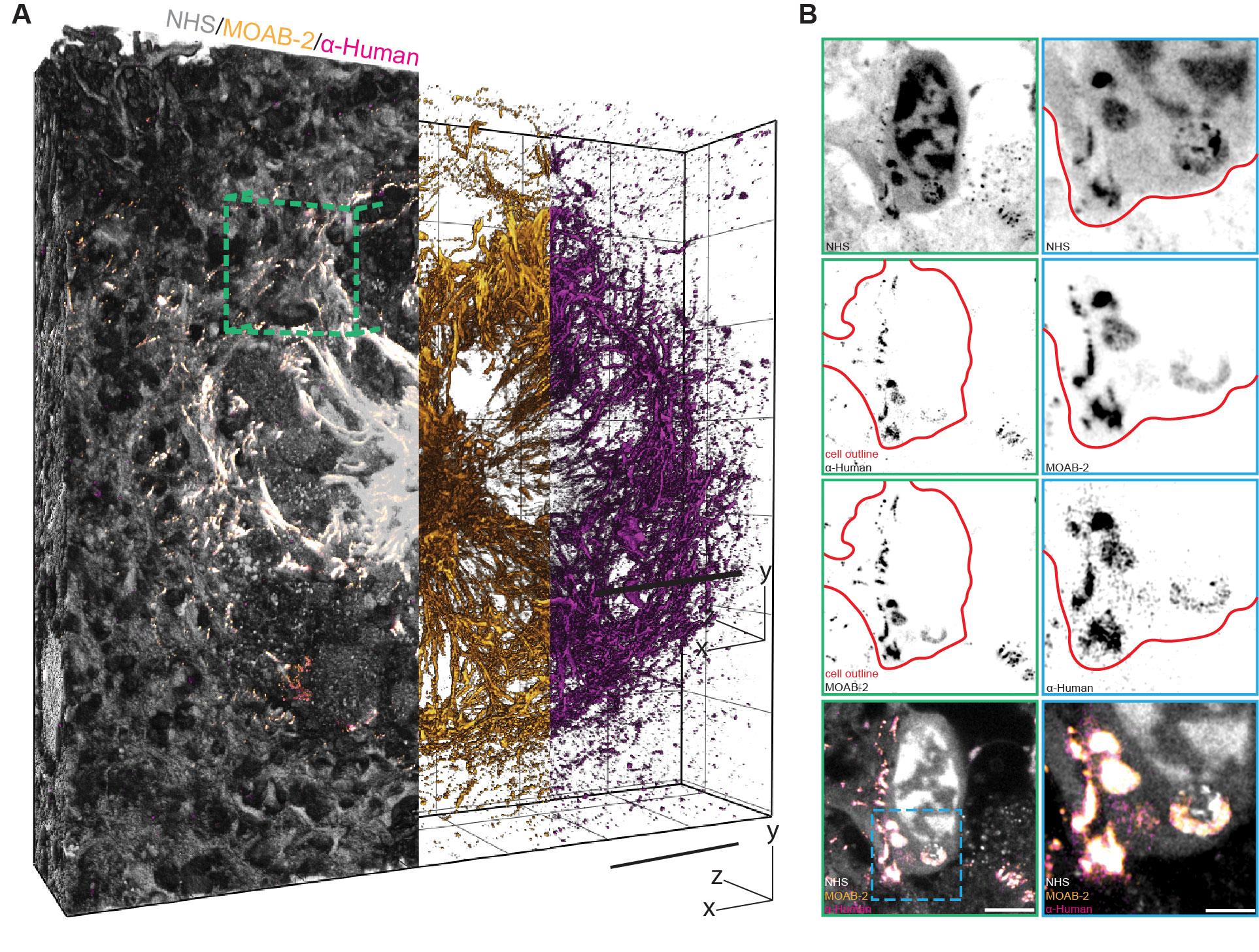

### Figure S7

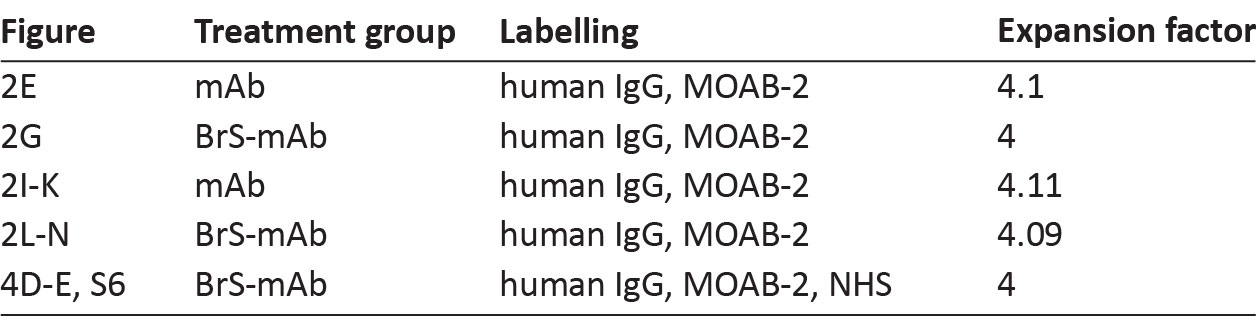
